# Recovering high-fidelity DNA methylation profiles from low-depth whole-genome bisulfite sequencing data with ASAHI

**DOI:** 10.64898/2026.12.22.776055

**Authors:** Janmajay Singh, Vicky Yao

## Abstract

Whole-genome bisulfite sequencing (WGBS) libraries are often sequenced at low depth to limit cost, leading to missing or noisy per-CpG methylation estimates. Minimum read-depth thresholds are commonly recommended for reliable downstream analyses, such as differentially methylated region (DMR) calling. However, filtering poorly covered CpGs can discard informative sites, whereas retaining them risks introducing unreliable measurements. Existing denoising and imputation methods can improve low-depth methylomes but often fail to preserve genuine biological variation. We introduce ASAHI, a slice-based, self-supervised transformer model that jointly denoises and imputes genome-wide methylation profiles from low-depth WGBS data. Using low-depth profiles simulated from a large, deeply sequenced cohort spanning 39 cell types, we demonstrate that ASAHI outperforms state-of-the-art baselines across sequencing depths when evaluated on unseen donors and cell types. ASAHI also generalizes to an independent WGBS dataset without any retraining. Crucially, ASAHI restores methylation variance toward matched high-depth reference levels and better preserves methylation patterns at cell-type-specific DMRs. These results establish ASAHI as a framework for recovering high-fidelity methylation profiles from shallow WGBS libraries, enabling more reliable biological discovery.

**Code availability:** https://github.com/ylaboratory/ASAHI

## 1 Introduction

Whole-genome bisulfite sequencing (WGBS) enables comprehensive profiling of DNA methylation at single-base resolution across the genome [1, 2], including promoters, gene bodies, and intergenic regions that targeted methylation assays miss [3, 4]. This comprehensive coverage makes WGBS data particularly valuable for characterizing known methylation signatures and discovering novel patterns through downstream analyses, such as cell-type deconvolution of heterogeneous tissues [5], epigenetic age prediction [6], and differentially methylated region (DMR) identification [7]. Such downstream analyses all rely on the methylation level at each CpG site, represented as *β* values, which are computed as the fraction of methylated reads among all reads covering a CpG. At low sequencing depths, this estimate is noisy [8, 9], and CpGs with no reads are left as missing values.

Although a sequencing depth of ∼30× is commonly recommended [10–12], achieving such coverage remains resource-intensive. Consequently, deeply sequenced WGBS datasets are more characteristic of large-scale projects such as ENCODE [13] and Loyfer et al. [14] than of much of the publicly available data in repositories such as the Sequence Read Archive (SRA) [15] (Figure 1A). For DMR discovery in particular, missingness and noise introduced by low sequencing depth can obscure genuine methylation differences or introduce apparent differential signals where none exist. When we downsampled the Loyfer et al. libraries, the number of DMRs called did not change much, but fewer and fewer matched those called at 30× (Figure 1B). Common strategies to mitigate unreliable methylation estimates impose minimum read-depth thresholds, effectively discarding poorly covered CpGs. However, such filtering further increases genomic missingness and removes potentially informative observations.

**Figure 1.**
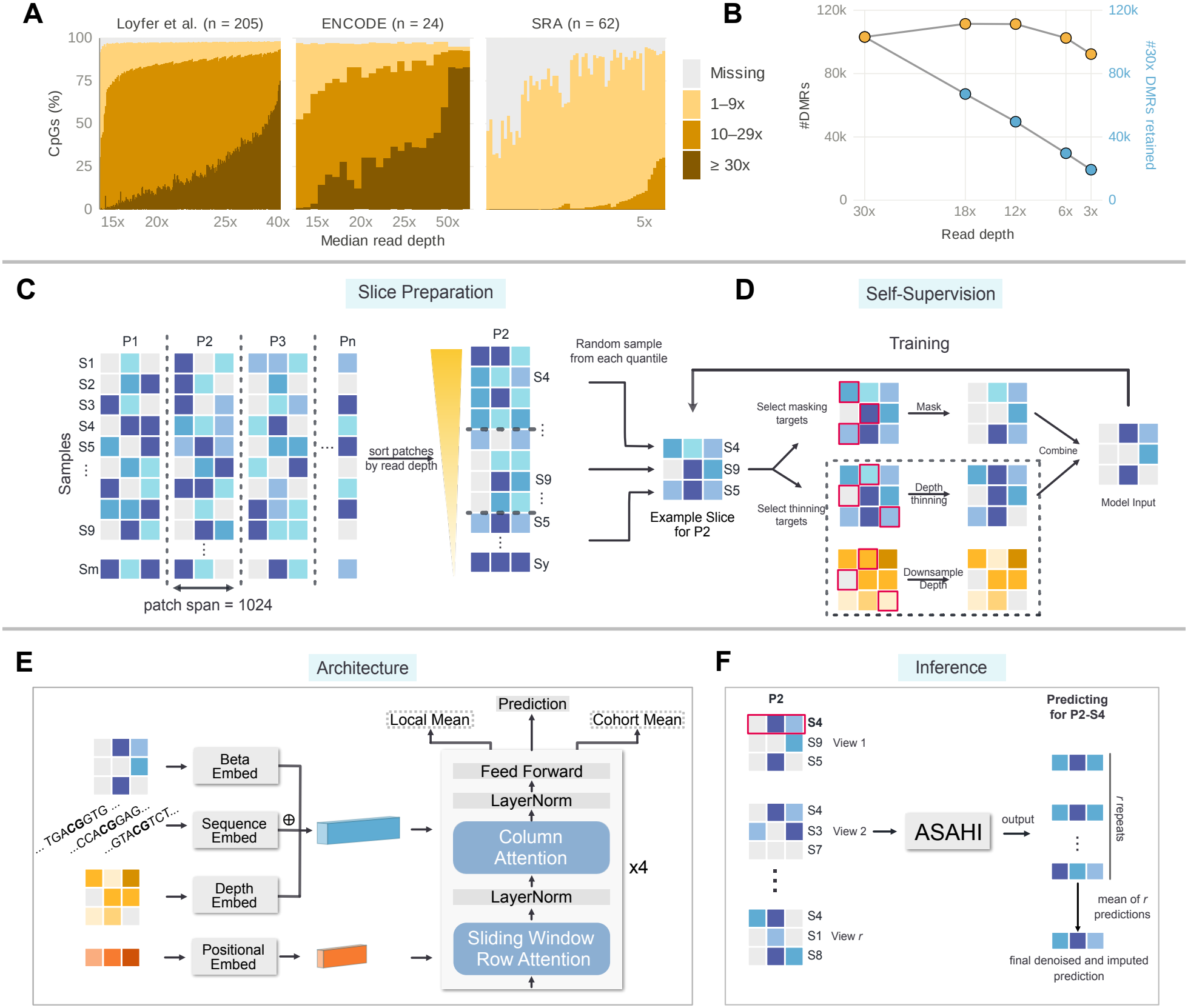
Overview of ASAHI. **(A)** Distribution of CpG coverage across three WGBS datasets. Each column represents a sample. Consortium-scale datasets generally exhibit higher sequencing depths, while many publicly available libraries have substantial fractions of poorly covered or missing CpGs. **(B)** Effect of sequencing depth on DMR analysis using the Loyfer et al. dataset downsampled to different depths. The total number of detected DMRs remains relatively stable, whereas the number of DMRs retained from the full-depth reference decreases with read depth. **(C)** ASAHI’s slice preparation workflow. Genome-wide methylation profiles are partitioned into contiguous patches of 1,024 CpGs. For each patch, samples are sorted by median read depth and divided into quantiles, from which they are drawn to construct fixed-height slices spanning different coverage levels. **(D)** Self-supervised training through complementary masking and read thinning. Randomly selected CpGs are either masked or subjected to simulated read downsampling to supervise imputation or denoising respectively. Read thinning modifies read counts, from which updated methylation estimates are calculated. The resulting corrupted slice serves as model input, while the original full-depth values at modified positions provide supervision. **(E)** ASAHI’s architecture combines methylation estimates, DNA sequence, read depth, and positional information through dedicated embeddings, followed by four attention blocks incorporating sliding-window attention across CpGs and column-wise attention across samples. Predictions are generated through a main methylation reconstruction head while two auxiliary heads estimating local and cohort-level methylation means are used only during training. **(F)** Inference across multiple slice compositions. Each target sample-patch pair is evaluated in multiple slices containing different accompanying samples, and the resulting predictions are averaged to produce the final denoised and imputed methylation estimates. Depth and *β*-values are distinguished by color throughout.

Recovering methylation from low-depth WGBS is thus a joint denoising and imputation problem, which has four notable challenges. First, noise is dependent on depth. A *β* measured from 2 reads is far less trustworthy than one measured from 20, and a missing CpG is simply the 0 read measurement of the same sampling process. Second, high read depth datasets are scarce, and there have been few cohorts sequenced at both low and high depths. Third, a useful method must be able to generalize to new libraries without retraining, often from cell types or tissues absent from its original training set. Fourth, while per-CpG accuracy is important, it is an incomplete goal. Methylation at many CpGs is dynamic across cell types and individuals [16, 17], and low depth can distort this variability. Sampling noise adds to the true variability and can make stable CpGs look more variable (*variance inflation*). Reconstructions that remove noise by pulling every library toward the cohort average can achieve low per-CpG error, but remove true variability as well (*variance attenuation*).

Existing methods address parts of this problem. Several focus on imputing missing CpGs rather than correcting noisy observations, using random forests [18], hidden Markov models [19], or convolutional autoencoders [20]. Other methods do not explicitly model depth-dependent measurement noise. BoostMe [21] implements a user-specified read-depth threshold to determine which observations to retain or replace, while CpG Transformer [22], originally developed for single-cell methylation data, uses binary methylation calls by default and does not incorporate read depth. RcWGBS [23] addresses noise in low-depth WGBS, but its convolutional architecture restricts it to local methylation patterns within individual libraries. Furthermore, existing approaches that leverage cross-sample information have limited generalizability to unseen samples. BoostMe incorporates cross-sample mean methylation as a predictive feature but fits a separate model for each sample, while CpG Transformer captures cross-cell methylation patterns through attention but relies on learned cell-type-specific embeddings. Consequently, applying these methods to new datasets requires additional model fitting or adaptation. To our knowledge, no existing method simultaneously models depth-dependent noise, learns cross-sample methylation patterns, and generalizes to unseen libraries without retraining.

Here, we introduce ASAHI (**A**ttention-based **S**elf-supervised **A**rchitecture for **H**igh-fidelity methylome **I**nference), a depth-aware, self-supervised transformer that jointly denoises and imputes low-depth WGBS methylomes (Figure 1C–F). ASAHI is motivated by the premise that noisy methylation estimates retain informative signal that, when combined with patterns across CpGs and samples, can improve estimation of underlying methylation levels. To leverage this information, ASAHI extends our earlier slice representation [20] to organize methylation profiles into compact genomic slices using depth-stratified sampling, ensuring representation across different sequencing coverage levels. Coupled with axial attention [24], these slices enable computationally tractable modeling of co-methylation patterns and cross-library covariation. ASAHI further introduces a depth-aware self-supervised learning strategy, read thinning, that captures how observed methylation estimates vary with sequencing coverage, allowing the model to jointly account for biological dependencies and measurement uncertainty. Together, these components aim to recover high-fidelity methylomes while retaining the biological variation that distinguishes cell types and conditions.

We demonstrate that ASAHI outperforms state-of-the-art methods in reconstructing low-coverage WGBS methylomes across sequencing depths on held-out cell types and donors, with improvements extending beyond per-CpG prediction accuracy to the recovery of biological variation and cell-type-specific DMRs. Furthermore, ASAHI generalizes to an independent WGBS dataset without retraining, supporting its potential to improve the reliability of existing low-depth methylomes for downstream biological analyses.

## 2 Methods

### 2.1 Overview

ASAHI takes a low-depth WGBS library and estimates methylation at every CpG, denoising those with reads and imputing those without (Figure 1C-F). It constructs genomic slices through depth-stratified sampling of WGBS methylomes (Section 2.2), learning from high-depth libraries corrupted to resemble shallow ones (Section 2.3), and reconstructs methylation profiles through repeated inference with different accompanying samples (Section 2.4).

For each library *s* and CpG *i* at genomic coordinate *x*_*i*_, let *d*_*is*_ and *k*_*is*_ denote the total and methylated read counts, respectively. The methylation estimate is *β*_*is*_ = *k*_*is*_*/d*_*is*_ when *d*_*is*_ *>* 0 and missing otherwise. Given the read counts of a new library, ASAHI predicts 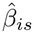 at every CpG, with the objective of recovering the estimate that would be obtained through high-depth sequencing of the same library. Because *k*_*is*_ is a binomial draw from *d*_*is*_ reads, the reliability of *β*_*is*_ depends strongly on depth, so ASAHI takes *d*_*is*_ as an input alongside *β*_*is*_. Rather than requiring paired low- and high-depth WGBS data, ASAHI learns from high-depth libraries by simulating the effects of shallow sequencing.

### 2.2 Slice construction

To borrow information across libraries, ASAHI presents them to the model together. We extend our previously introduced slice representation [20]: each chromosome is divided into contiguous, non-overlapping patches, each spanning a fixed number of *p* CpGs but a variable genomic distance. For each patch, a slice is constructed by stacking the methylation profiles of *h* samples, yielding an *h* × *p* matrix. This representation captures local co-methylation patterns across CpGs and variation between samples at the same genomic positions, while keeping the computational cost of downstream matrix multiplications independent of cohort size.

To ensure representation across sequencing coverage levels, ASAHI constructs slices through depth-stratified sampling (Figure 1C). For each patch, training samples are ranked by their mean read depth, including zero-depth (missing) CpGs, and divided into *q* equally sized strata. At each training epoch, samples within each stratum are shuffled, and *h/q* samples are drawn from each to construct slices with randomized row order. Each sample-patch pair is used at most once per epoch, with any remainder excluded. This approach ensures representation across the patch’s empirical coverage range while exposing each sample-patch pair to different accompanying samples across epochs, providing multiple contextual views as a form of data augmentation.

### 2.3 Self-supervision

ASAHI is trained on high-depth WGBS data using two complementary self-supervised tasks: masking for imputation and read thinning for denoising (Figure 1D). At each training epoch, disjoint sets of observed CpGs are randomly selected within each slice and uniformly across libraries, with their original *β* estimates retained as supervision targets.

For imputation, each observed CpG is masked with probability 0.2, forming the set H. For denoising, a nominal 20% of the remaining observed positions are selected, with those having read depth *d*_*is*_ ≥ 5 forming the set *T*. At each selected position, methylated and unmethylated reads are independently downsampled according to:

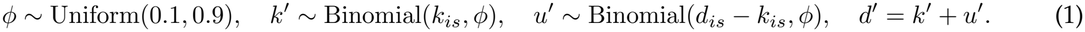

The resulting *β* estimate *k*′*/d*′ and read depth *d*′ replace the original inputs. Positions where thinning leads to *d*′ = 0 become missing, while those retaining reads remain visible without any indication to the model that thinning occurred. Thus, read thinning introduces depth-dependent measurement noise while preserving the relationship between methylation estimates and their observed depth. All other positions remain unchanged and are excluded from supervision and serve only to provide context.

The primary objective minimizes mean squared error (MSE) against the original high-depth methylation estimates over the joint supervised sets:

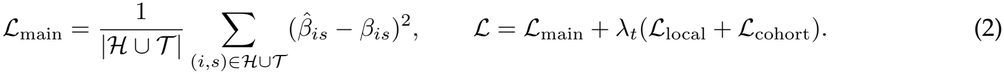

Two auxiliary MSE objectives additionally predict the mean high-depth methylation of neighboring observed CpGs within ±500 bp of the target in the same sample (*L*_local_) and the cohort mean at each target CpG across training samples (*L*_cohort_). Both are evaluated at supervised positions, excluding undefined targets.

### 2.4 Model architecture, training, and inference

ASAHI embeds each slice entry from its methylation estimates, read depth, DNA sequence, and positional information, then applies four axial transformer layers and a per-CpG prediction head (Figure 1E). Each *β*_*is*_ is linearly projected, with missing and masked positions represented by a separate learned mask embedding. Depth *d*_*is*_ receives a learned embedding, with missing and masked CpGs assigned depth zero and thinned CpGs their thinned depth *d*′. The 1,001 bp sequence centered on each CpG is encoded using two convolutional layers and a fully connected layer shared across libraries as in CpG Transformer [22]. The 3 embeddings are then concatenated and projected to the model dimension.

Each layer applies axial attention [24], first along CpGs within each sample, then across samples at each CpG, each followed by a feed-forward network with residual connections and layer normalization. CpG-axis attention uses a Longformer [25] like sliding-window of *w* CpGs and, because CpGs are unevenly distributed across the genome, incorporates base-pair distances 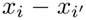 through the relative positional encoding of Transformer-XL [26]. Sample-axis attention does not use positional encoding, making the model equivariant to sample ordering and allowing inference on unseen samples without needing any retraining. The two auxiliary heads (Section 2.3) provide additional supervision to guide representation learning during training and are discarded at inference.

Separate models were trained for each chromosome and cross-validation fold, and the model with the lowest validation MSE at thinned CpGs was selected. To reconstruct a low-depth WGBS methylome, ASAHI constructs multiple slices per target sample-patch combination, with the target sample accompanied by different sets of high-depth reference samples (Figure 1F). The target occupies one row, while the remaining *h* − 1 rows contain reference samples drawn from the training cohort. Unlike during training, no masking or read thinning is applied, allowing the model to use all observed methylation estimates and their corresponding read depths to jointly denoise observed CpGs and impute missing ones. Only predictions for the target sample are retained, and the auxiliary heads are discarded during inference. Because predictions may depend on the accompanying reference samples, each target sample-patch pair is evaluated in *r* slices with independently sampled companions. The resulting predictions are averaged to reduce dependence on any particular reference sample combination.

### 2.5 Datasets and experiment setup

We used Loyfer et al. as our primary dataset, comprising 205 WGBS samples from 135 donors across 39 FACS-purified human cell types, sequenced at approximately 30× genome-wide coverage. For independent evaluation, we used 12 ENCODE samples from 10 donors, representing eight tissues and four cultured primary cell samples. Both datasets were processed using a uniform pipeline. Analyses were performed on chromosomes 1, 11, and 21, containing 2.38M, 1.33M, and 462K CpGs, respectively, based on the hg38 reference genome.

To simulate low-depth sequencing, deduplicated BAM files were randomly downsampled using samtools view [27] at fractions of 0.1, 0.2, 0.4, and 0.6, sampling paired reads together. Methylation calls were then regenerated using the same pipeline as the original data. We refer to the resulting datasets as 3×, 6×, 12×, and 18×, respectively, corresponding to approximate genome-wide sequencing depths.

To assess generalization to unseen cell types and donors, we performed five-fold cell-type holdout cross-validation using the 30 cell types with available downsampled data (99 samples). Each sample was assigned to exactly one test fold, ensuring that its cell type was absent from training. To additionally prevent donor overlap, all samples from test donors were excluded from the corresponding training and validation sets. The independent ENCODE dataset was evaluated without model retraining.

### 2.6 Competing methods

We benchmarked ASAHI against three published methods and two simple baselines using the same cross-validation folds. CpG Transformer employs sample-specific embeddings that require fine-tuning for inference on unseen samples. To avoid training on held-out test samples and ensure a fair comparison, we removed these embeddings while retaining the remaining architecture, allowing inference without fine-tuning. RcWGBS uses a convolutional neural network incorporating DNA sequence within ±50 bp and the 50 nearest covered CpGs on either side of each target and was explicitly designed for bulk WGBS profile denoising. BoostMe uses gradient boosting trained on each sample’s own observed methylation data, only imputing CpGs below a specified minimum read depth (which we set to 5×) while retaining observed estimates at or above this threshold. We did not use its cross-sample average feature to prevent information leakage from other test samples. Finally, we also included two additional baselines: CpG mean, which predicts the mean high-depth methylation level at each CpG across the fold’s training samples, representing a commonly used imputation strategy; and Obs, which retains the original low-depth estimates unchanged as a reference for evaluating reconstruction performance.

### 2.7 Performance evaluation

We evaluate only CpGs with ground-truth (GT) read depth ≥10× to limit uncertainty in the reference methylation values. CpGs observed in the low-depth input are evaluated for denoising, while unobserved positions are evaluated for imputation. MSE is computed per sample across all three evaluated chromosomes.

To comprehensively evaluate biological signal preservation, we examine both cross-sample variance and cell-type-specific methylation differences. For each observed CpG in the low-depth input, variance is computed across identical sets of samples. We quantify variance recovery using Spearman correlation with GT variance. For cell-type-specific analyses, we identify DMRs from full-depth data using wgbstools [28] in a one-vs-all design for 23 cell types across 96 samples on chromosomes 1, 11, and 21. DMR calling requires at least five CpGs per region, a maximum length of 1,500 bp, minimum coverage of 5×, target/background quantiles of 0.5/0.025, and a minimum mean methylation difference of 0.3. These GT DMRs serve as the reference for both methylation signal recovery and downstream DMR identification.

To assess recovery of cell-type-specific signals, we calculate deviations from the background methylation within GT DMRs. For each CpG *i*, let *b*_*i*_ denote the mean GT methylation across background samples. For evaluated, input-observed positions in held-out samples of the corresponding cell type, we define the GT and denoised deviations as 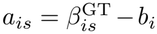 and 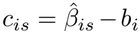, respectively. Agreement between the collections of deviations, *a* and *c*, is quantified using Lin’s concordance correlation coefficient (CCC) [29]:

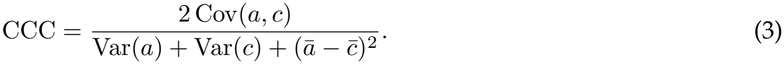

Unlike Pearson correlation, CCC penalizes systematic shifts in deviations as well as attenuation of their magnitude. To evaluate downstream DMR identification, we independently call DMRs from downsampled and reconstructed profiles using the same wgbstools parameters. Downsampled profiles retain observed read counts, whereas reconstructed CpGs are assigned a synthetic coverage equal to their median depth across the fold’s training samples. DMR recovery is evaluated using F1 against the GT reference set, defining matches by any bp overlap and averaging scores across cell types.

### 2.8 Implementation details

We used patches of *p* = 1,024 CpGs and slices of *h* = 8 libraries drawn from *q* = 4 depth strata (quartiles), two per stratum. The auxiliary loss weight was *λ*_*t*_ = 0.25 min(1, *t/*10), where *t* is the epoch index starting at zero. Embeddings of *β* (32 dimensions), depth (8) and sequence (32) were projected to a model dimension of 64. Each of the four layers used 8 attention heads of 8 dimensions and a CpG-axis window of *w* = 21, giving a receptive field of 81 CpGs. Models were trained with Adam [30] (learning rate 5 × 10^−4^, batches of 16 slices) for at most 100 epochs, with early stopping after five epochs without improvement in validation MSE. At inference, each library-patch pair was evaluated in *r* = 5 slices, each with seven reference libraries drawn uniformly with replacement from the training cohort.

## 3 Results

### 3.1 ASAHI accurately denoises and imputes low-depth methylomes in unseen cell types

We first evaluated ASAHI’s denoising and imputation accuracy across sequencing depths using cross-validation with held-out cell types and donors. ASAHI consistently achieved the lowest MSE across all four sequencing depths for both tasks (Figure 2A). For denoising, ASAHI outperformed CpG Transformer at lower depths, achieving MSE of 0.018 and 0.013 at 3× and 6×, respectively, compared with 0.021 and 0.017 for CpG Transformer. At higher depths, ASAHI continued to improve, achieving MSE of 0.006 and 0.003 at 12× and 18×, respectively, outperforming even Obs (all *p*≤ 2.7 ×10^−14^, Wilcoxon signed-rank test). Notably, its advantage at 18× demonstrates that denoising remains beneficial even for relatively deep methylation profiles. ASAHI demonstrated similarly consistent performance in imputation, with MSE remaining between 0.022 and 0.024 across all four depths, compared with 0.025-0.031 for the strongest competing methods (all *p* ≤1.7 × 10^−15^, except 18×: *p* = 4.0 × 10^−4^). These results demonstrate that ASAHI generalizes across sequencing depths and to unseen cell types and donors.

**Figure 2.**
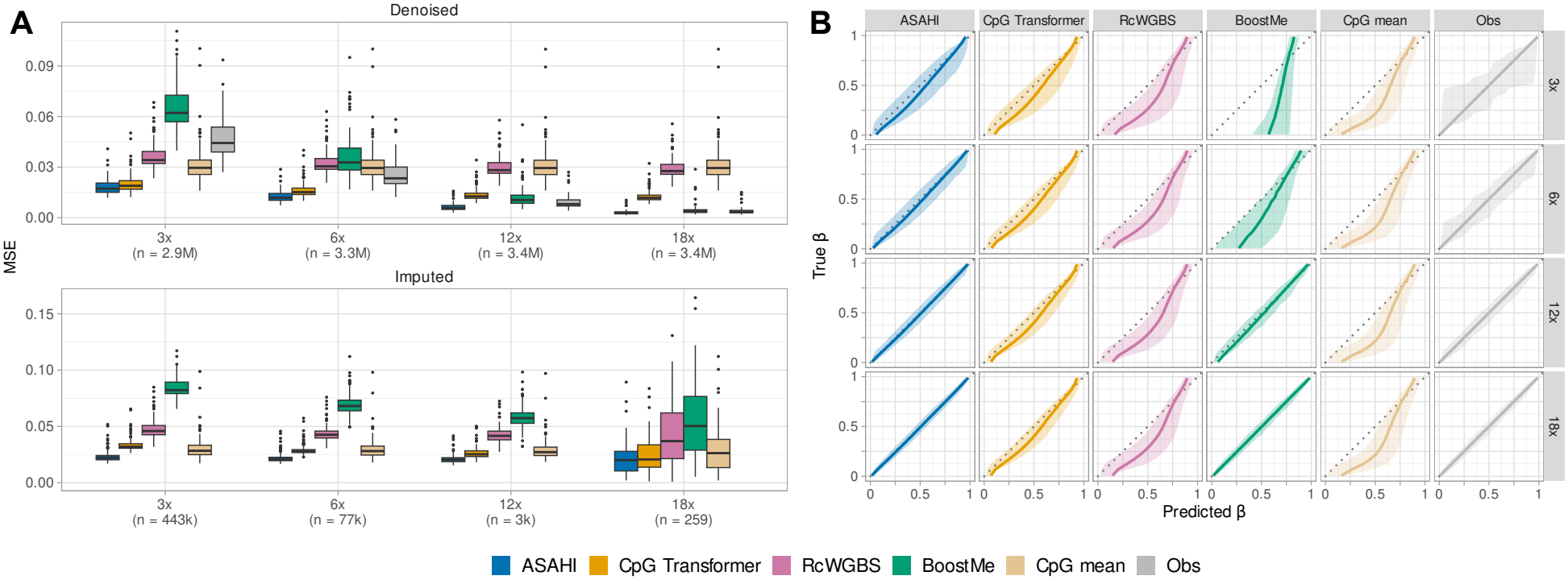
Comparison of methylation reconstruction accuracy and calibration across sequencing depths. **(A)** MSE for denoising and imputation on held-out Loyfer et al. cell types and donors. CpGs require ground-truth coverage *≥* 10*×* ; evaluated CpG counts are indicated below each depth. **(B)** Agreement between predicted and high-depth reference methylation levels across methods and tested depths. Shaded regions show the interquartile ranges, and dotted diagonals indicate perfect agreement.

Baseline methods exhibited markedly different behavior as sequencing depth increased. Obs MSE decreased with depth but remained above ASAHI, while BoostMe approached Obs at higher depths despite poor imputation. CpG Transformer and RcWGBS underperformed Obs at higher depths. Notably, CpG mean was the second-best imputation method at 3× and outperformed RcWGBS and BoostMe across all depths, demonstrating the strength of cohort averages as an MSE baseline.

We further examined how accurately each method recovered methylation levels across the range of GT *β* values (Figure 2B). At 3×, ASAHI showed the closest agreement with the reference among predictive methods, particularly at hypomethylated CpGs (*β <* 0.05), where its mean prediction was 0.06 compared with 0.11 for CpG Transformer and 0.16 for CpG mean. Despite its competitive imputation MSE, CpG mean exhibited substantial bias toward intermediate methylation levels, predicting an average *β* of 0.50 at CpGs with true methylation between 0.20 and 0.25. In contrast, Obs remained centered near the reference values, with variability decreasing as sequencing depth increased. This highlights that low reconstruction error alone does not guarantee faithful recovery of methylation patterns, motivating further evaluation of biological signal preservation.

### 3.2 ASAHI generalizes to an independent dataset without retraining

To assess ASAHI’s ability to generalize without retraining, we evaluated the Loyfer-trained models on an independent ENCODE dataset. Unlike the FACS-purified cell populations used for training, bulk tissues contain heterogeneous mixtures of cell types, providing a distinct setting for evaluating reconstruction performance. Despite this difference, ASAHI maintained accuracy comparable to its performance on the Loyfer dataset and achieved the lowest mean MSE for both denoising and imputation across sequencing depths (Table 1), with a near-tie in imputation at 18×, where only 16 CpGs per sample remained missing on average. For denoising, MSE decreased from 0.018 at 3× to 0.003 at 18×, significantly outperforming the strongest competing methods at 6×, 12×, and 18× (all *p* = 0.0088, Wilcoxon signed-rank test). Imputation MSE similarly remained between 0.021 and 0.025 across depths, although improvements over competing methods were statistically significant only at 12× (*p* = 0.017). These results demonstrate that ASAHI maintains competitive reconstruction accuracy across distinct biological sample compositions without requiring retraining on the target dataset.

**Table 1.** Evaluation of ASAHI on an independent ENCODE WGBS dataset without retraining. Denoising and imputation at tested depths in 12 samples (chromosomes 1, 11, and 21). Values are mean *±*SD across samples, evaluated at identical CpGs with ground-truth coverage *≥*10*×*. 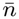 is the mean number of evaluated CpGs per sample; **Bold** and <u>underlined</u> values indicate the lowest and second-lowest distinct MSE per column.

|  | Denoised |  |  |  | Imputed |  |  |  |
| Method | 3x | 6x | 12x | 18x | 3x | 6x | 12x | 18x |
|---|---|---|---|---|---|---|---|---|
| *n̄* | 3.02M | 3.27M | 3.32M | 3.32M | 298k | 51k | 1.5k | 16 |
| ASAHI | **0.018**±0.004 | **0.012**±0.004 | **0.005**±0.002 | **0.003**±0.001 | **0.025**±0.010 | **0.024**±0.008 | **0.023**±0.006 | **0.021**±0.019 |
| CpG Transformer | 0.020±0.009 | 0.016±0.008 | 0.014±0.008 | 0.013±0.007 | 0.033±0.010 | 0.029±0.009 | 0.027±0.007 | **0.021**±0.019 |
| RcWGBS | 0.039±0.015 | 0.035±0.014 | 0.032±0.013 | 0.031±0.013 | 0.049±0.016 | 0.046±0.013 | 0.043±0.014 | 0.031±0.021 |
| BoostMe | 0.052±0.025 | 0.032±0.021 | 0.011±0.008 | 0.004±0.002 | 0.078±0.022 | 0.070±0.021 | 0.060±0.019 | 0.049±0.037 |
| CpG mean | 0.029±0.019 | 0.029±0.019 | 0.029±0.019 | 0.029±0.019 | 0.029±0.018 | 0.029±0.017 | 0.031±0.017 | 0.028±0.028 |
| Obs | 0.042±0.013 | 0.022±0.009 | 0.008±0.003 | **0.003**±0.001 | – | – | – | – |

We further examined whether ASAHI’s performance gain was consistent across genomic regions (Figure 3). Improved reconsruction accuracy was observed consistently across the whole chromosome, averaging 0.0128 MSE compared with 0.0186 for CpG Transformer. Importantly, ASAHI also achieved the lowest methylation variance error in over 99% of windows, indicating that its reconstruction advantage extended beyond per-CpG accuracy to the preservation of inter-sample variation. Furthermore, ASAHI’s reconstruction error showed little association with CpG density (Spearman *ρ* = − 0.08), compared with *ρ* = − 0.50 for CpG mean. Together, these findings support ASAHI’s ability to reconstruct methylation profiles across diverse genomic regions and biological sample types without retraining.

**Figure 3.**
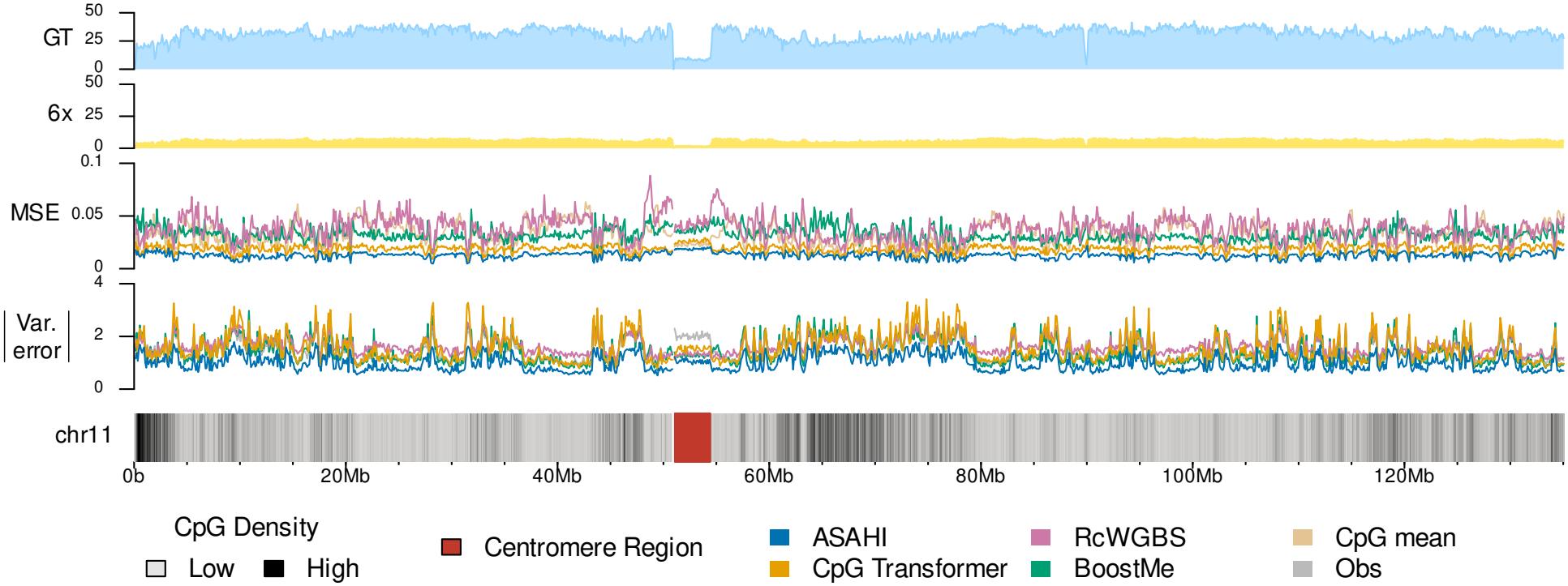
Chromosome-wide evaluation of beta reconstruction and variance preservation on ENCODE. Performance of ASAHI and baseline methods across chromosome 11, evaluated on ENCODE WGBS downsampled to 6*×* depth, without model retraining. All tracks summarize measurements in non-overlapping 100 kb genomic windows. From top to bottom, tracks show: (1) mean sequencing coverage of the high-depth ground truth (GT) and (2) 6*×* downsampled input; (3) MSE between predicted and ground-truth methylation estimates, calculated for each sample across eligible observed and imputed CpGs; (4) absolute log_2_ ratio of predicted to ground-truth methylation variance across samples, where zero indicates perfect variance preservation; and (5) CpG density, with the centromere highlighted in red. Lower values indicate better performance for both MSE and variance error. CpG mean is excluded from the variance track because its predictions have no inter-sample variance.

### 3.3 ASAHI preserves biological variance while reducing sequencing noise

Although low reconstruction MSE indicates agreement with reference methylation levels, it does not necessarily imply preservation of important biological variation across samples. We therefore evaluated how accurately ASAHI recovers per-CpG methylation variance across 99 samples representing 30 cell types. Across 3.86 million CpGs, ASAHI achieved the highest Spearman correlation with GT variance at every sequencing depth, increasing from *ρ* = 0.945 at 3× to *ρ* = 0.992 at 18× (Figure 4B). At 3×, the next-best method, CpG Transformer, achieved *ρ* = 0.902, whereas at higher depths, unmodified observations (Obs) provided the strongest baseline, reaching *ρ* = 0.989 at 18×. These findings indicate that ASAHI preserves the relative variation between CpGs even under substantial sequencing noise.

**Figure 4.**
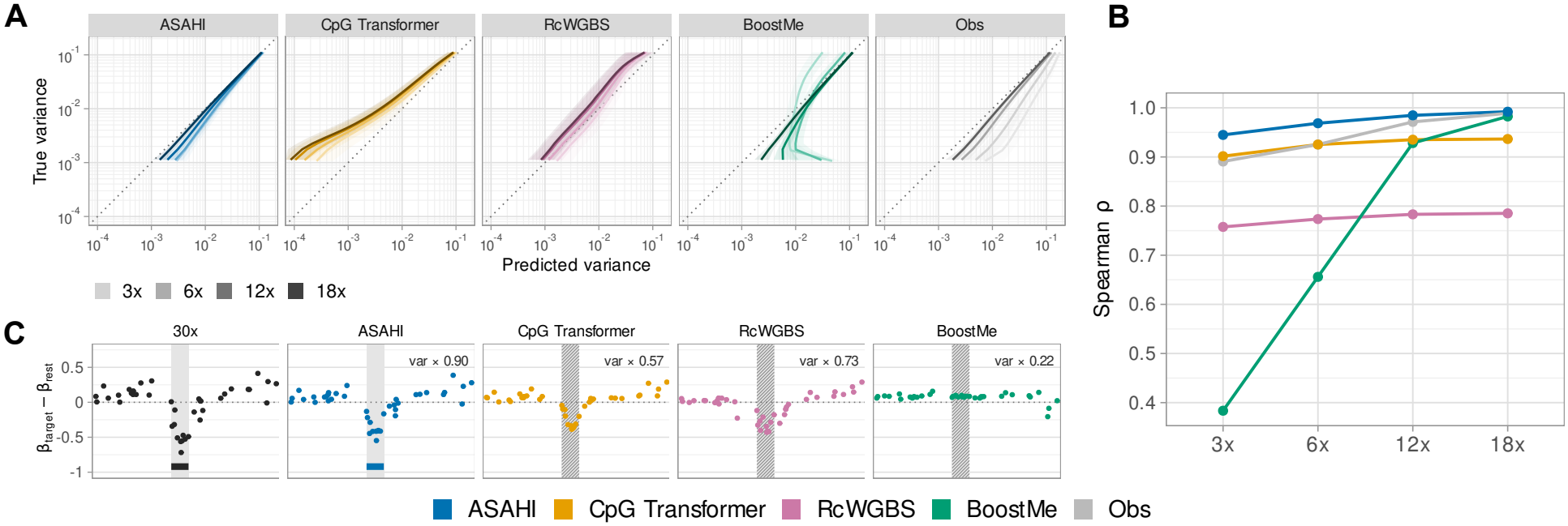
ASAHI better preserves biologically meaningful methylation variation. **(A)** Comparison of predicted and ground-truth per-CpG methylation variance across tested Loyfer et al. samples, evaluated at four simulated sequencing depths across 3 chromosomes. Shaded regions indicate the interquartile range of predicted variance. The dotted diagonal represents perfect variance preservation, with deviations to the right and left indicating variance inflation and attenuation, respectively. **(B)** Spearman correlation between reconstructed and reference per-CpG variance, evaluated on the same CpGs as in (A). CpG mean is excluded from both panels because its predictions have no variation. **(C)** Example of a cell-type-specific DMR in oligodendrocytes (chr11:8,313,052–8,313,388), illustrating the effect of variance attenuation on DMR recovery. Points represent the difference in mean beta between target cell type and the background, shown for the full-depth reference (30*×*) and predictions reconstructed from 3*×* inputs. The shaded region marks the reference DMR, with solid horizontal bars indicating a detected DMR and hatching indicating the absence of a call. Values in the upper-right corners report the median ratio of predicted to ground-truth per-CpG variance across the DMR.

Comparing reconstructed and GT variance revealed distinct patterns of distortion among competing methods (Figure 4A). Unmodified observations substantial variance inflation at low depths, with a median predicted-to-GT variance ratio of 3.44 at 3×, reflecting sampling noise. Conversely, CpG Transformer exhibited variance attenuation, with median ratios decreasing from 0.68 at 3× to 0.44 at 18 ×, despite increasingly reliable input measurements. RcWGBS compressed variation, particularly among highly variable CpGs, while BoostMe approached the behavior of unmodified observations as sequencing depth increased. In contrast, ASAHI maintained variance closer to the reference across depths, with median ratios of 1.38 at 3× and 1.04 at 18×, thus reducing noise-driven variance inflation while avoiding the substantial attenuation observed with competing reconstruction methods.

Preserving the magnitude of methylation variation is particularly important for identifying cell-type-specific differences, which can be obscured when reconstruction methods shrink variations toward the cohort mean. At 3 ×, ASAHI recovered 81.5% of the 10% most variable CpGs, compared with 71.9% for CpG Transformer and 64.2% for unmodified observations. As an illustrative example, we examined a 336 bp hypomethylated DMR in oligodendrocytes (Figure 4C). ASAHI retained 90% of the reference variance across this region, compared with 57% for CpG Transformer, 73% for RcWGBS, and 22% for BoostMe. Importantly, ASAHI also preserved the magnitude of differential methylation relative to background cell types (mean difference −0.35, compared with −0.42 in the ground truth), allowing the region to be identified as a DMR by wgbstools, whereas the competing reconstructions did not yield a call. Together, these results demonstrate that ASAHI more faithfully recovers inter-sample methylation variation, supporting its potential to preserve biologically meaningful differences in low-depth WGBS data.

### 3.4 ASAHI retains cell-type-specific signal and improves DMR calling from low-depth data

We next investigated whether ASAHI preserves cell-type-specific differences, which are essential for DMR discovery. This presents a particularly challenging test under cell-type holdout, as the model must recover methylation patterns that distinguish cell types absent from its training data. We evaluated the recovery of these differences within reference DMRs using CCC (Methods, Section 2.7). ASAHI achieved the highest CCC across all 23 evaluated cell types and depths, increasing from 0.831 at 3× to 0.974 at 18 × (Figure 5A; all *p* = 1.4 ×10^−6^, Wilcoxon signed-rank test). Notably, ASAHI also improved upon Obs, particularly at 3×, where Obs achieved a mean CCC of just 0.738. This demonstrates that ASAHI can recover cell-type-specific methylation differences even when the corresponding cell types and donors are absent from training.

**Figure 5.**
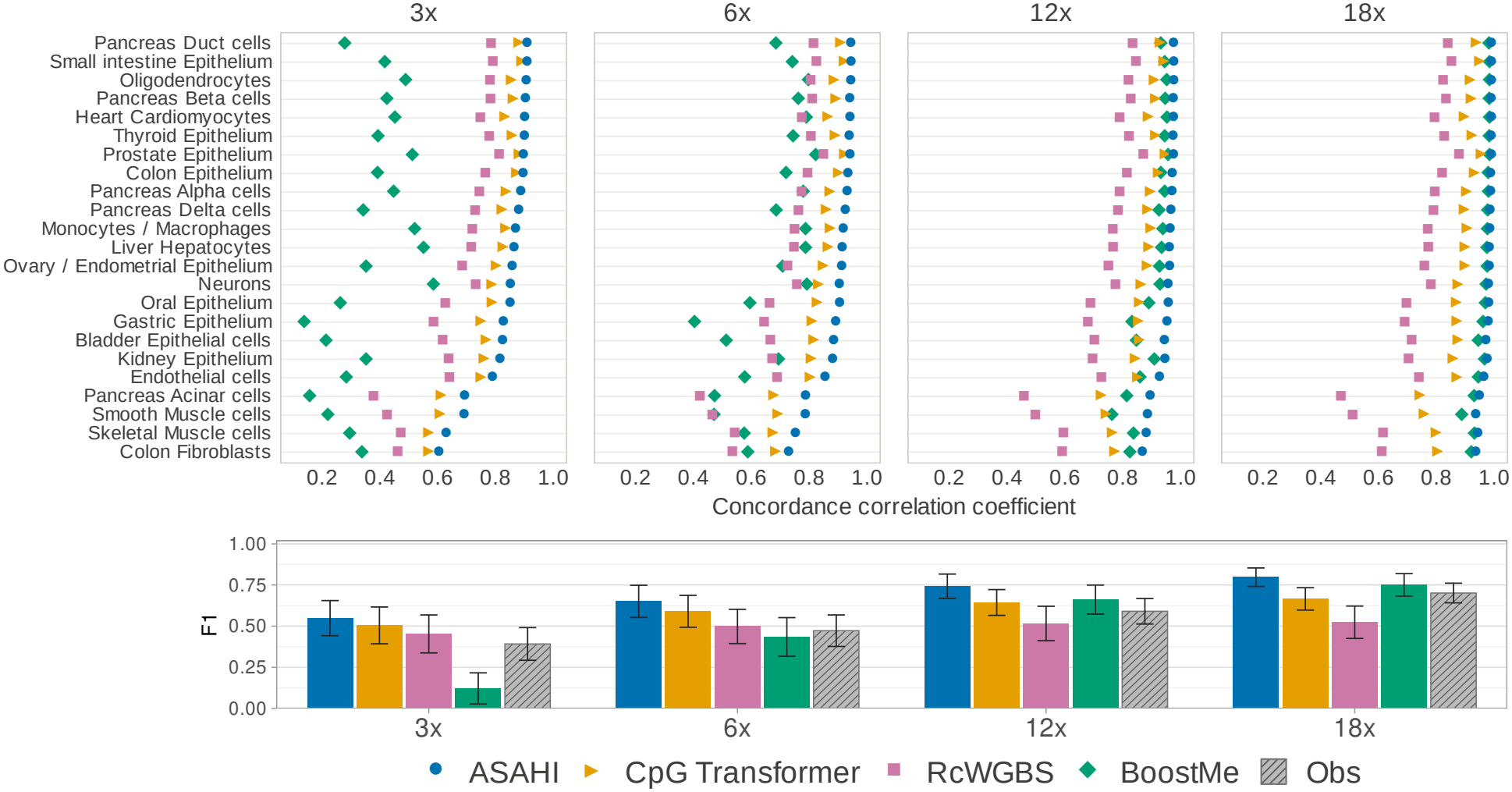
ASAHI recovers cell-type-specific methylation patterns and improves DMR detection at low sequencing depths. **(A)** Lin’s CCC for reconstructed versus background cell-type-specific methylation differences within full-depth DMRs, across 23 held-out cell types and four depths. Cell types are ordered by ASAHI’s CCC at 3*×*. CpG mean and Obs are omitted from this panel. **(B)** Mean DMR-recovery F1 against full-depth reference calls, with error bars showing standard deviation across cell types. Analyses use chromosomes 1, 11, and 21.

The remaining methods exhibited substantial differences in their ability to preserve these signals. CpG Transformer was the strongest reconstruction baseline at lower depths, but its CCC increased only modestly from 0.781 at 3× to 0.879 at 18×, falling below Obs at higher depths. This is consistent with the attenuation of inter-sample variance observed previously (Figure 4A). RcWGBS similarly exhibited lower concordance than Obs across all depths, while BoostMe improved from 0.367 to 0.965 as increasing coverage allowed it to retain more of the original measurements. Together, these results highlight that reconstruction methods can reduce prediction error while suppressing cell-type-specific methylation differences, reinforcing the importance of evaluating biological fidelity beyond per-CpG accuracy.

We further examined whether improved preservation of cell-type-specific methylation translated into improved DMR recovery (Figure 5B). ASAHI achieved the highest mean F1 across all depths, increasing from 0.549 at 3× to 0.797 at 18×, compared with 0.392 and 0.701 for Obs, respectively. ASAHI also consistently outperformed CpG Transformer, which achieved F1 scores of 0.505 and 0.666 at the corresponding depths (*p* = 3.8 × 10^−6^, Wilcoxon signed-rank test). At 3×, this improvement was driven primarily by greater precision (0.672 versus 0.569 for CpG Transformer and 0.389 for Obs), indicating fewer spurious DMR calls while retaining comparable recall. Importantly, among 52,472 reference DMRs missed by Obs at 3×, ASAHI recovered 14,642 (27.9%), including 3,979 regions not recovered by any competing method. These findings demonstrate that ASAHI’s improvements extend beyond methylation reconstruction to more reliable detection of biologically meaningful differences from shallow WGBS data.

### 3.5 Ablation studies validate key architectural choices

To assess the contribution of ASAHI’s individual components, we systematically removed each component while retaining the remaining architecture (Table 2). The complete model achieved the lowest MSE for both denoising and imputation across all four sequencing depths, indicating that each component contributed to reconstruction accuracy. Among the ablations, removing read thinning produced the largest overall increase in MSE, emphasizing the importance of simulating depth-dependent measurement noise during self-supervised training. Notably, without read thinning, denoising MSE improved less at higher sequencing depths, consistent with the limited depth adaptation observed for CpG Transformer. Similarly, reducing slice height to one, thereby eliminating cross-sample attention, substantially increased reconstruction error, demonstrating the benefit of incorporating methylation patterns across samples rather than relying solely on individual profiles.

**Table 2.** Ablation study evaluating the contributions of ASAHI’s architectural and training components. Denoising and imputation MSE across tested depths, evaluated at identical CpGs with ground-truth coverage *≥*10*×* within each setting. Rows are ordered by mean relative MSE increase across the eight settings. Bold and underlining indicate the lowest and second-lowest distinct MSE per column.

|  | Denoised |  |  |  | Imputed |  |  |  |
| Version | 3x | 6x | 12x | 18x | 3x | 6x | 12x | 18x |
|---|---|---|---|---|---|---|---|---|
| ASAHI | **0.0168** | **0.0111** | **0.00511** | **0.00242** | **0.0203** | **0.0191** | **0.0182** | **0.0278** |
| w/o read thinning | 0.0215 | 0.0121 | 0.00562 | 0.00335 | 0.0253 | 0.0235 | 0.0230 | 0.0496 |
| w/o slice (height 1) | 0.01915 | 0.01299 | 0.00583 | 0.00278 | 0.02680 | 0.02693 | 0.02311 | 0.03781 |
| w/o mean heads | 0.0197 | 0.0114 | 0.00545 | 0.00328 | 0.0246 | 0.0223 | 0.0217 | 0.0441 |
| w/o cohort mean head | 0.0196 | 0.0114 | 0.00546 | 0.00322 | 0.0259 | 0.0236 | 0.0216 | 0.0399 |
| w/o local mean prediction head | 0.0192 | 0.0132 | 0.00632 | 0.00301 | 0.0231 | 0.0220 | 0.0220 | 0.0379 |
| w/o depth channel | 0.0191 | 0.0112 | 0.00543 | 0.00323 | 0.0241 | 0.0222 | 0.0210 | 0.0412 |
| w/o sequence embedding | 0.0193 | 0.0112 | 0.00543 | 0.00327 | 0.0238 | 0.0215 | 0.0206 | 0.0418 |

Removing the auxiliary local and cohort mean prediction heads, either individually or together, also increased MSE, suggesting that both objectives contribute useful supervision during training. Likewise, excluding read-depth embeddings or DNA sequence information consistently reduced reconstruction accuracy, although their contributions were generally smaller than those of read thinning and cross-sample modeling. Together, these results support ASAHI’s combination of depth-aware self-supervision, cross-sample attention, and complementary training objectives for accurate reconstruction of low-depth WGBS methylomes.

## 4 Discussion

In this study, we introduced ASAHI, a self-supervised transformer framework for jointly denoising and imputing low-coverage WGBS methylomes. By integrating sequencing depth, local genomic context, and methylation patterns across samples, ASAHI learns to reconstruct high-fidelity methylation profiles without requiring paired low- and high-depth training data. Across simulated sequencing depths, ASAHI consistently outperformed existing methods in reconstruction accuracy and generalized to an independent WGBS dataset without retraining. Our ablation studies further demonstrated the contributions of depth-aware self-supervision, cross-sample modeling, and auxiliary prediction objectives to performance.

Importantly, we found that improvements in per-CpG prediction accuracy do not necessarily translate into better recovery of biologically meaningful methylation variation. Methods that produce accurate individual estimates may nevertheless attenuate biological differences between samples, potentially obscuring signals relevant to downstream analyses such as DMR discovery. Beyond reducing reconstruction error, ASAHI more faithfully recovers per-CpG methylation variance and cell-type-specific methylation differences, resulting in improved detection of DMRs, with gains roughly equivalent to doubling sequencing read depth. These findings highlight the importance of evaluating methylome reconstruction methods not only through prediction accuracy but also through their ability to recover biological signals.

While ASAHI demonstrates promising performance, several limitations remain. Our evaluations rely primarily on uniform downsampling of deeply sequenced WGBS libraries, which may not fully capture technical biases introduced during library preparation or sequencing at genuinely low depths. Furthermore, ASAHI reconstructs methylation estimates without directly modeling the uncertainty associated with each prediction. Since downstream analyses such as DMR calling often require read counts to quantify statistical confidence, our current evaluation assigns synthetic coverage based on the median read depth across training samples. However, this approximation does not necessarily reflect the reliability of reconstructed estimates. Future work could investigate uncertainty-aware reconstruction and principled estimation of effective read depth, alongside validation on independently generated low-depth WGBS datasets and additional downstream applications.

In summary, ASAHI provides a generalizable approach for improving the reliability of low-depth WGBS methylomes while retaining methylation variation relevant to biological interpretation. By recovering informative measurements that might otherwise be discarded or treated as unreliable, ASAHI has the potential to expand the utility of existing public methylation datasets and enable more effective analyses under limited sequencing budgets.

